# Optimal foraging and following: modelling how seabirds follow fishing vessels

**DOI:** 10.64898/2026.12.24.776646

**Authors:** Joe Morford, Jonathan Rutter, Charlie Pilgrim, Patrick J. Lewin, Joe Wynn, Katrina Siddiqi-Davies, Alex Kacelnik, Tim Guilford

**Author notes:** These authors contributed equally (Joe Morford, Jonathan Rutter).

## Abstract

Animals must make decisions about where, when, and how to forage to efficiently acquire resources. One strategy for increasing foraging efficiency is to follow other animals or moving agents, such as vehicles, that generate predictable resources. Foraging theory relates exploitation strategies to consequent benefits and costs, and here we apply this approach by formalising such situations in which consumers follow resource-generating agents. We develop a model inspired by seabird-vessel interactions, in which vessels create foraging opportunities through turbulence, bait, and discards, and during catch retrieval. These interactions can also expose birds to bycatch risk; hence understanding this behaviour is important for informing mitigation strategies. We apply the Marginal Value Theorem, which describes how foragers should allocate time between exploiting resource patches and travelling between them to maximise energy acquisition. Unlike classical applications of this theorem, our model assumes that patch residence time and travel time are proportional: the longer a consumer remains at a site, the longer it must travel to reach the next one. We find that optimal patch residence time increases with the fixed investment costs of foraging in each patch, such as take-off and landing costs. Conversely, optimal residence time is independent of bird and vessel velocity. Finally, we find that the frequency of visiting patches, and consequently approaching the vessel, a potential proxy for bycatch risk, decreases with vessel velocity and the fixed investment costs of foraging. More broadly, our framework provides a predictive approach for quantifying the foraging behaviour of consumers of mobile resources.

**Highlights:**

- We extend optimal foraging theory to consumers following mobile agents.
- Our model is based on seabirds following fishing vessels to forage.
- Optimal patch residence time is independent of bird and vessel velocity.
- Optimal residence time increases with fixed investment costs of foraging in a patch.
- The rate of visiting patches, and hence vessel approaches, may proxy bycatch risk.

## 1 Introduction

Foraging is a fundamental behaviour that requires animals to balance the energetic benefits of food acquisition against the costs of searching for, locating, and obtaining food. Optimal foraging theory provides a framework for understanding how animals make decisions about where, when, and how to forage in ways that maximise their net energy gain [Charnov, 1976, Pyke et al., 1977, Pyke, 1984, Stephens and Krebs, 1986]. These decisions are influenced by the distribution, abundance, and accessibility of food resources, as well as the time and energy required to exploit them. In particular, when food resources are distributed unevenly across space and time, animals must decide how to allocate their foraging effort between different opportunities. Such decisions may involve balancing the benefits of continuing to exploit a known food source against the costs of searching for and travelling to alternative resources.

Animals can reduce the costs associated with locating and acquiring food by exploiting predictable foraging opportunities. For example, individuals may learn to return to locations where resources are reliably available, or take advantage of the activities of other animals that make food more accessible. This can be observed across many taxa when animals forage on resources exposed by disturbances created by other animals, allowing them to access food that would otherwise be difficult to obtain [Dominguez et al., 2023], a phenomenon termed the beater effect [Belt, 1874]. A classic example is observed in barn swallows, which feed on insects that are disturbed and sent into the air by the movements of large mammals [Dean and MacDonald, 1981]. Additionally, geese and ducks are known to follow hippopotamuses, and guineafowl to follow buffalo, to forage on disturbed invertebrates and vegetation on the ground [Pooley, 1967]. Consequently, following other animals can provide an efficient means of identifying and sustaining profitable foraging opportunities.

Anthropogenic activities have introduced additional, predictable foraging opportunities into many environments. Some animals have learned to associate vehicles and vessels with feeding opportunities and consequently follow them to exploit associated resources, for instance dolphins forage on prey disturbed by vessels [Bonizzoni et al., 2022], and gulls and corvids scavenge behind ploughs, where the soil disturbance exposes hidden invertebrates. One striking instance is observed when seabirds forage on food available behind fishing vessels, such as the bait or discards, or on the catch during retrieval [Bicknell et al., 2013,Garthe and Hüppop, 1994,Garthe and Scherp, 2003,Hayashi, 2026,Kuepfer et al., 2022, Sherley et al., 2020, Votier et al., 2004]. For example, black-browed albatrosses (*Thalassarche melanophris*) are known to approach vessels repeatedly, landing to feed before taking off and flying to catch up with the vessel, as illustrated in Figure 1 [Rutter et al., 2025]. Such behaviours are widespread across seabirds, with at least half of the world’s seabird species known to exploit resources from fisheries [Votier et al., 2023]. However, these interactions expose seabirds to bycatch risk, posing a significant threat to seabird populations globally [Dias et al., 2019, Grémillet and Boulinier, 2009, Phillips et al., 2016]. Understanding the behavioural mechanisms underlying these interactions is therefore important for identifying opportunities to develop and inform effective bycatch mitigation strategies.

**Figure 1:**
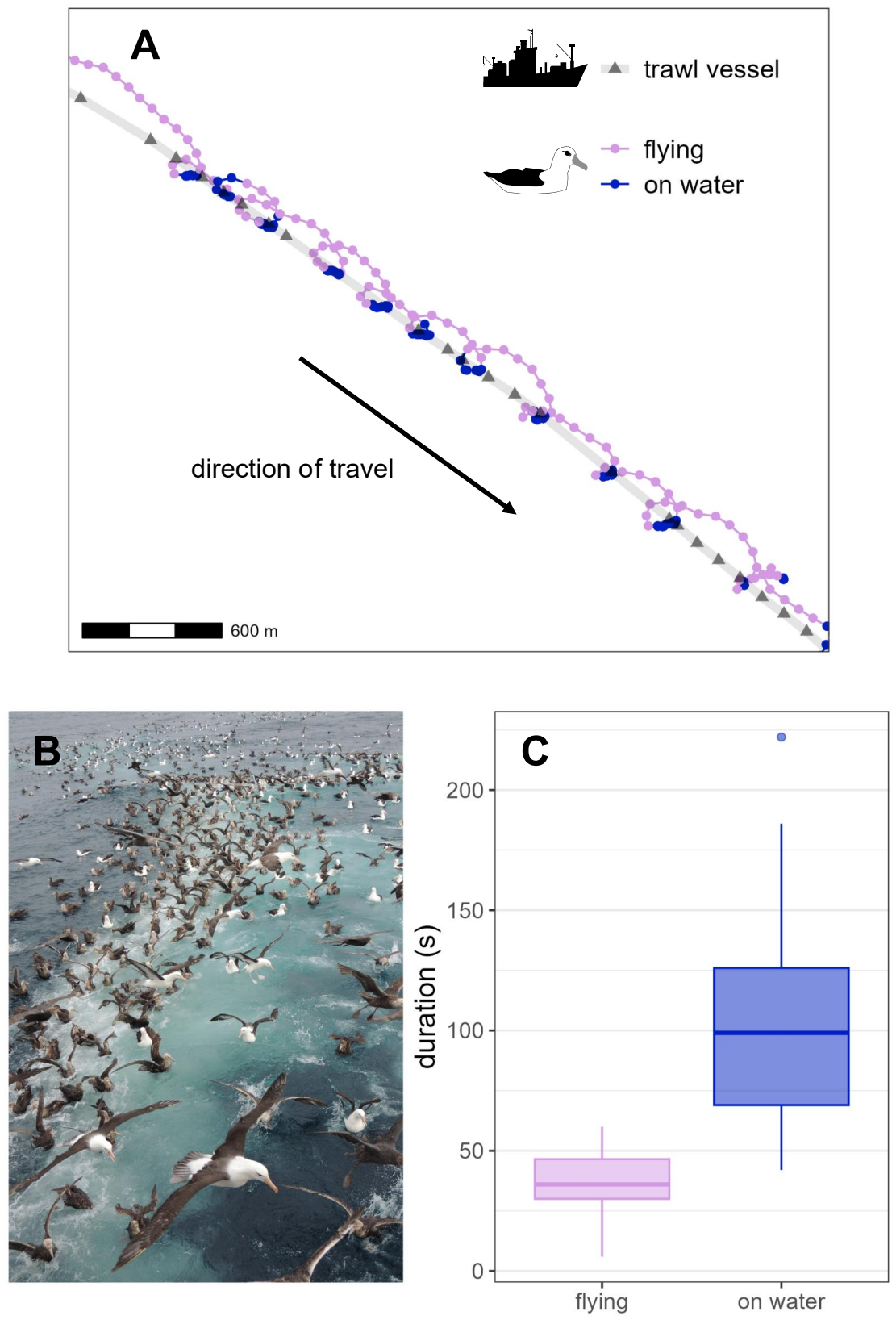
Seabirds following fishing vessels to forage. (A) A black-browed albatross (*Thalassarche melanophris*) forages in the wake of a trawl fishing vessel. Coloured points show GPS fixes, with purple indicating periods when the bird was in flight and blue indicating periods when it was on the water. The vessel track is shown in grey. (B) Photograph of albatrosses and petrels behind a similar vessel in a similar location. Photo: Leo Tamini. (C) The distribution of durations of flight (“catch-up times”) and on-water (“patch residence times”) periods during this sequence, between the first and last landing. Data from [Rutter et al., 2025].

This mode of foraging generates a trade-off for the seabird between (a) fully exploiting the food available in its current patch, and (b) leaving the patch to follow the vessel and gain access to further resources at the next foraging opportunity. This can be viewed as an extension of the classical patch-foraging problem in which resources within a stationary patch are depleted over time and the forager must determine when the diminishing rate of energy gain is no longer sufficient to justify remaining. Delaying departure allows an animal to extract additional resources from the current patch, but provides diminishing returns as resources deplete and are depressed through the forager’s consumption, degradation, or consumption by other foragers; this can be costly if the animal could obtain a higher rate of food acquisition elsewhere. Conversely, leaving too early may result in resources being abandoned while they are still profitable to exploit, and reaching a new patch incurs travel costs and uses time in which the animal could otherwise be feeding. In the present case, however, leaving the current patch does not simply involve moving to another location: the bird must also catch up with a moving vessel to access the next foraging opportunity, increasing the time and energetic costs of reaching the next foraging opportunity the longer the bird delays. The optimal departure time may therefore depend not only on the immediate rate of food acquisition and the diminishing returns of remaining in the current patch, but also on the costs of catching up with the vessel. These include travel costs, which will depend on the time spent exploiting each patch, and the costs of taking off and landing in each patch.

To model and understand this mode of foraging behaviour, we adapt the Marginal Value Theorem (MVT), which has been widely used in behavioural ecology to explain how animals should allocate time and energy across resource patches [Charnov, 1976, Menezes, 2022, Stephens and Krebs, 1986]. The MVT captures the trade-off between the benefits of increased time spent exploiting a patch of diminishing resources and the travel cost required to reach a new patch. It posits that an animal will stay in a resource patch as long as the marginal rate of return (i.e., the benefit gained from continued foraging) exceeds the average rate of return in the environment, and predicts that longer travel times between patches should favour longer patch occupancy times. Here, we extend the MVT to capture the dynamics generated by this mode of foraging in the wake of moving agents, in which available foraging patches get further away the longer an animal delays leaving its current patch. This model can help predict when a forager should abandon a patch, based on the diminishing returns of the current food source and the expected value of catching up with the moving agent.

## 2 Model

We develop a model of an animal foraging in patches generated by another agent moving at constant velocity. A patch is defined as a spatially and temporally localised foraging opportunity associated with the passage of the agent. The model is adapted from Charnov’s Marginal Value Theorem and based on seabirds feeding behind fishing vessels.

In the model, the birds are either in the patch (feeding, searching, taking off, and landing), or catching up with the vessel. We assume that the bird is stationary when foraging in the patch, and hence that there is a linear relationship between patch occupancy time (*t*) and the catch-up time (*T* ), determined by the ratio of the velocity of the bird when catching up with the vessel (*b*) and the velocity of the vessel (*v*). During the time spent exploiting a patch, the vessel travels a distance *vt*. The bird must subsequently travel this distance at a relative velocity (with respect to the vessel) of *b* − *v*. Therefore, the time required to catch up is:

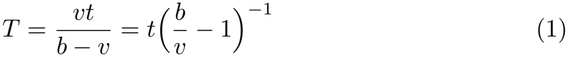

where *b > v*, and *t >* 0. Here *b* and *v* are 1-dimensional velocities along the vessel’s trajectory during the catch-up period *T* .

We set out the following expression for the net rate of energy gain, *R*(*t*):

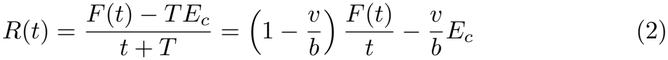

where:

- *E*_*c*_ is the energy cost per unit time of catching up with the vessel (*E*_*c*_ *>* 0).
- *F* (*t*) is the net energy acquired when foraging in the patch.

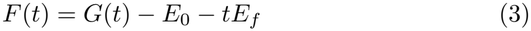

- *G*(*t*) is the gross energy acquired when foraging in the patch.
- *E*_0_ is a fixed energy investment cost associated with foraging in each patch - it does not scale with time in a patch, but represents the costs of activities required to forage in each patch, such as taking off and landing (*E*_0_ *>* 0).
- *E*_*f*_ is the energy cost per unit time of foraging in the patch (*E*_*f*_ *>* 0).

Substituting *F* (*t*) into *R*(*t*) gives:

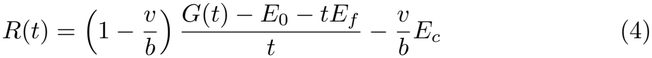

### 2.1 Gross energy acquisition function, *G*(*t*)

We assume that the cumulative energy acquired in the patch increases with patch residence time, while the marginal rate of acquisition eventually approaches zero, such that *G*(0) = 0, *G*^′^(*t*) ≥ 0, and *G*^′^(*t*) → 0 as *t* → ∞. Food in the patch can decline both as a function of the bird’s consumption (resource depletion), and as a function of the time since the vessel passed by, through degradation, sinking or consumption by other foragers (resource depression). There are several possible functions that could be used to model energy acquisition in the patch. These include functions with a second derivative that is always negative for positive *t* (*G*^′′^(*t*) *<* 0 ∀ *t >* 0); two examples are:

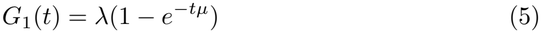

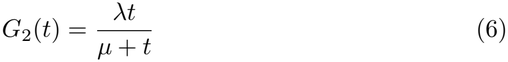

Alternatively, the relationship between cumulative energy acquisition and patch residence time may be sigmoidal, such that the second derivative is not strictly negative and marginal returns initially increase before subsequently declining, such as:

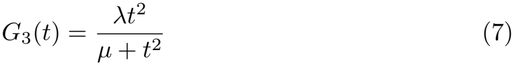

In each case, we use the same symbols of *λ* and *µ* for convenience, and assume that *λ >* 0 and *µ >* 0, such that the functions meet the conditions outlined above.

### 2.2 Finding the optimal patch residence time

We assume that a unique optimal patch residence time exists. This requires that foraging behind the vessel is beneficial for at least some patch residence time (*R*(*t*) *>* 0 for some *t*), and that *R*(*t*) has a single maximum. For the gross energy acquisition functions considered here, which are either strictly concave or sigmoidal with a single inflection point, the condition for an optimum has at most one positive solution. We therefore expect a unique optimal residence time under these assumptions.

We differentiate *R*(*t*) (as in Equation 2) with respect to *t*:

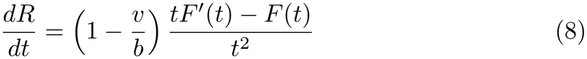

To find the optimal patch residence time *t*^*^, we set *dR*(*t*)*/dt* = 0, obtaining:

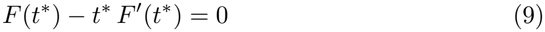

Hence, we find that the optimal leaving time occurs when the marginal net rate of resource acquisition in the patch equals the average net rate of energy acquisition across time in the patch:

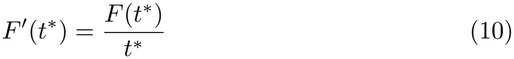

Substituting, we find:

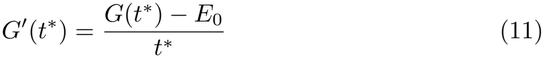

The net rate of energy gain with optimal patch residence time is then given by:

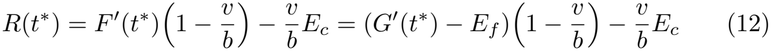

In the classical Marginal Value Theorem, the marginal net rate of acquisition at the optimal leaving time is equal to the average net rate of energy acquisition across the complete foraging cycle, such that *R*(*t*^*^) = *F* ^′^(*t*^*^). In contrast, in our model, because the time required to reach the next patch increases in proportion to the time spent in the current patch, the optimal leaving time is reached when the marginal net rate of acquisition is equal to the average net rate of acquisition across time in the patch.

### 2.3 Patch visit frequency

The optimal patch residence time also determines the frequency with which the bird visits new patches. This is equivalent to the frequency of approaching the vessel, a potential proxy for bycatch risk. We define the frequency of patch visits, *ρ*(*t*), as the number of foraging cycles completed per unit time:

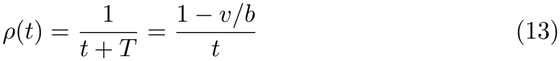

### 2.4 General assumptions

We assume that energy intake within a patch is continuous, such that energy is accumulated progressively throughout patch exploitation. Although individual prey capture events are discrete, this provides a reasonable approximation when birds consume multiple small prey items, break larger food items into smaller pieces, or feed on dispersed resources such as the oily slick associated with fishing vessels. Treating intake as continuous allows cumulative energy acquisition to be represented as a differentiable function of patch residence time, simplifying the analysis of optimal patch departure.

We also assume that the vessel generates foraging opportunities continuously. Thus, once the bird catches up with the vessel, it can immediately begin exploiting a new patch. The model therefore describes a deterministic sequence of foraging opportunities with no uncertainty in the timing or location of the next patch. This assumption is most appropriate for systems in which a moving agent continuously or regularly generates resources, but may be less appropriate when resources are generated intermittently or unpredictably [Kuepfer et al., 2022].

We assume that, upon leaving a patch, the bird travels directly towards the vessel rather than exploiting other patches encountered along the way. This simplifies the model by restricting the bird’s choices to deciding when to leave a patch and catch up with the vessel, rather than also considering whether to exploit alternative patches during transit. This assumption is consistent with a system in which patch profitability declines with time since generation, such that newly generated patches are generally more profitable than older ones.

Finally, the model is asocial, treating the focal bird’s decisions independently of other individuals. In reality, competition and interference could reduce resource availability and alter the value of following a vessel, while the presence of other foragers could also provide information about resource location. These social interactions could create strategic feedbacks that are not captured by an individual-level optimality model and would require a game-theoretic approach.

## 3 Results

### 3.1 Optimal patch residence time

We find that the optimal patch residence time occurs when: *F* ^′^(*t*^*^) = *F* (*t*^*^)*/t*^*^ . This indicates that the bird should leave the patch when the marginal net acquisition rate in the patch equals the average net acquisition rate across time in the patch. This corresponds to the point where the function *F* (*t*) intersects its tangent that passes through the origin, as shown in Figure 2.

**Figure 2:**
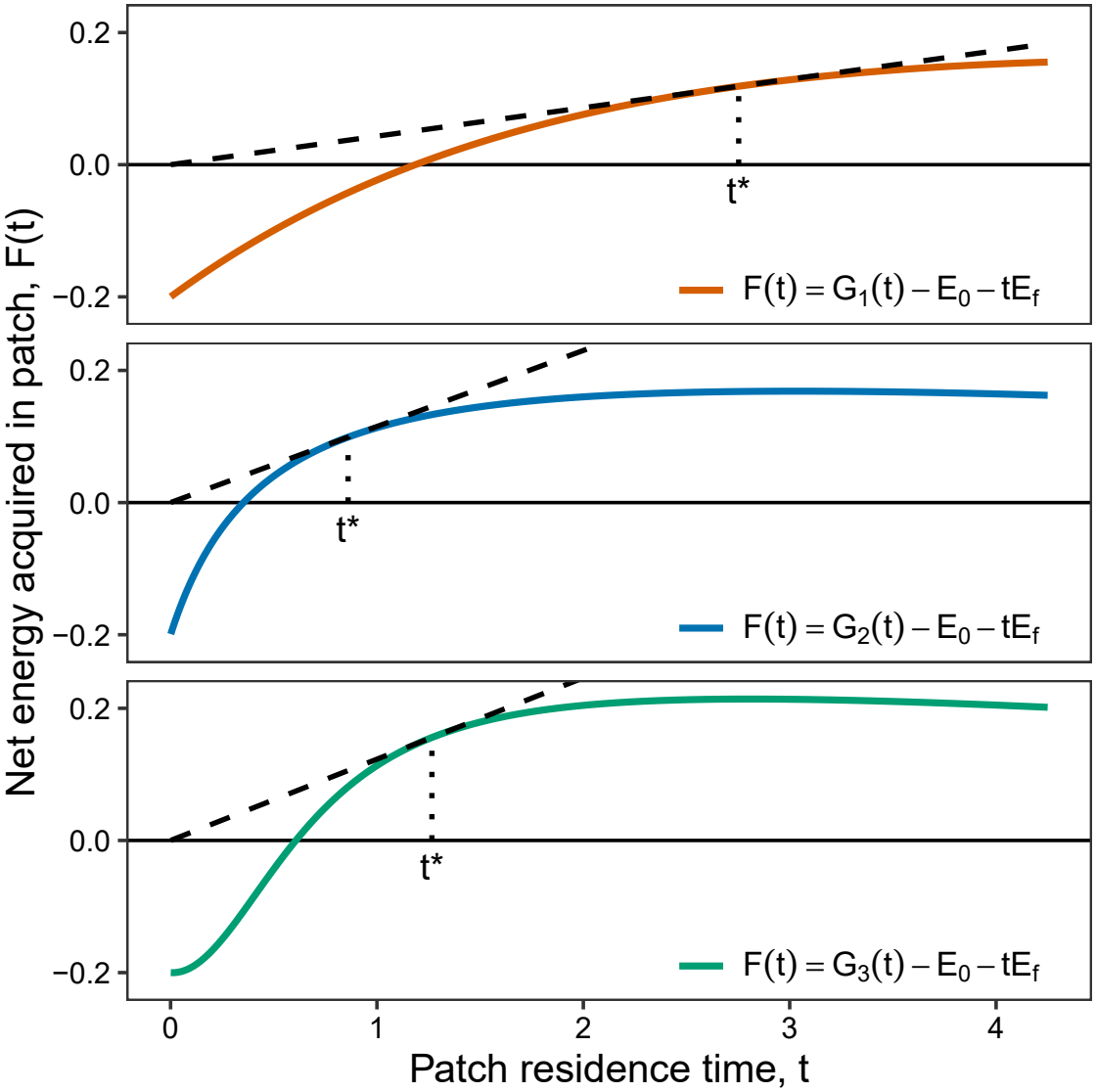
Optimal patch residence time solution. The optimal departure time from a patch is reached when the marginal net acquisition rate in the patch equals the average net acquisition rate across time in the patch. Three possible net patch acquisition functions are shown; in each case: *λ* = 0.5, *µ* = 0.5, *E*_0_ = 0.2, *E*_*f*_ = 0.02. The dashed lines represent the tangents to each function that pass through the origin, showing the average net rate of acquisition across time in the patch (up to the optimal patch residence time, *t*^*^). The point of intersection denotes the optimal patch residence time, *t*^*^, indicated by the dotted vertical line to the *x*-axis.

Examining Equation 11 indicates that the optimal patch residence time is likely to depend on the fixed investment costs of foraging in each patch (*E*_0_) and on the gross energy acquisition function (*G*(*t*)). In contrast, the optimal patch residence time does not depend on bird velocity (*b*), vessel velocity (*v*), catch-up cost rate (*E*_*c*_) or foraging cost rate (*E*_*f*_ ), with these parameters absent in the solution of optimal patch residence time.

### 3.2 Perturbing the net energy acquisition function

To understand how optimal behaviour changes under varying net energy acquisition functions, we perform a linear perturbation:

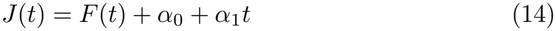

Given that, at the optimum, the condition *J* (*t*^*^) − *t*^*^*J* ^′^(*t*^*^) = 0 must hold, we obtain:

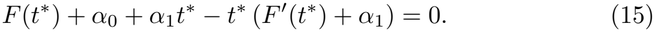

The linear perturbation terms cancel, and rearranging gives:

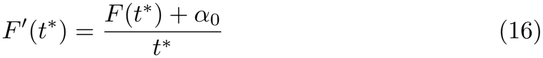

Again, this condition has a geometric interpretation: the value of *t*^*^ following perturbation can be found by taking the tangent line to *F* (*t*) that passes through the point (0, −*α*_0_); the optimal patch residence time under the perturbation is given by *t* at the point of intersection.

From this, we can infer the following:

- **Constant (***α*_0_**) perturbations**: Optimal patch residence time decreases with positive constant perturbations (and vice-versa), given that the acquisition functions are concave at the point of intersection (*F* ^′′^(*t*^*^) *<* 0) such that positive values of *α*_0_ shift the point of intersection towards smaller values of *t*^*^.
- **Linear (***α*_1_**) perturbations**: Linear perturbations to *F* (*t*) do not affect the solution for *t*^*^.

Thus, we conclude that positive constant perturbations (positive *α*_0_), such as reductions in fixed investment costs of foraging in each patch (smaller values of *E*_0_), should lead to shorter optimal patch residence times, and vice-versa (Figure 3A). In contrast, linear perturbations of the net energy acquisition function (non-zero *α*_1_), such as changes in foraging cost rate (*E*_*f*_ ), do not influence the optimal residence time in the model.

**Figure 3:**
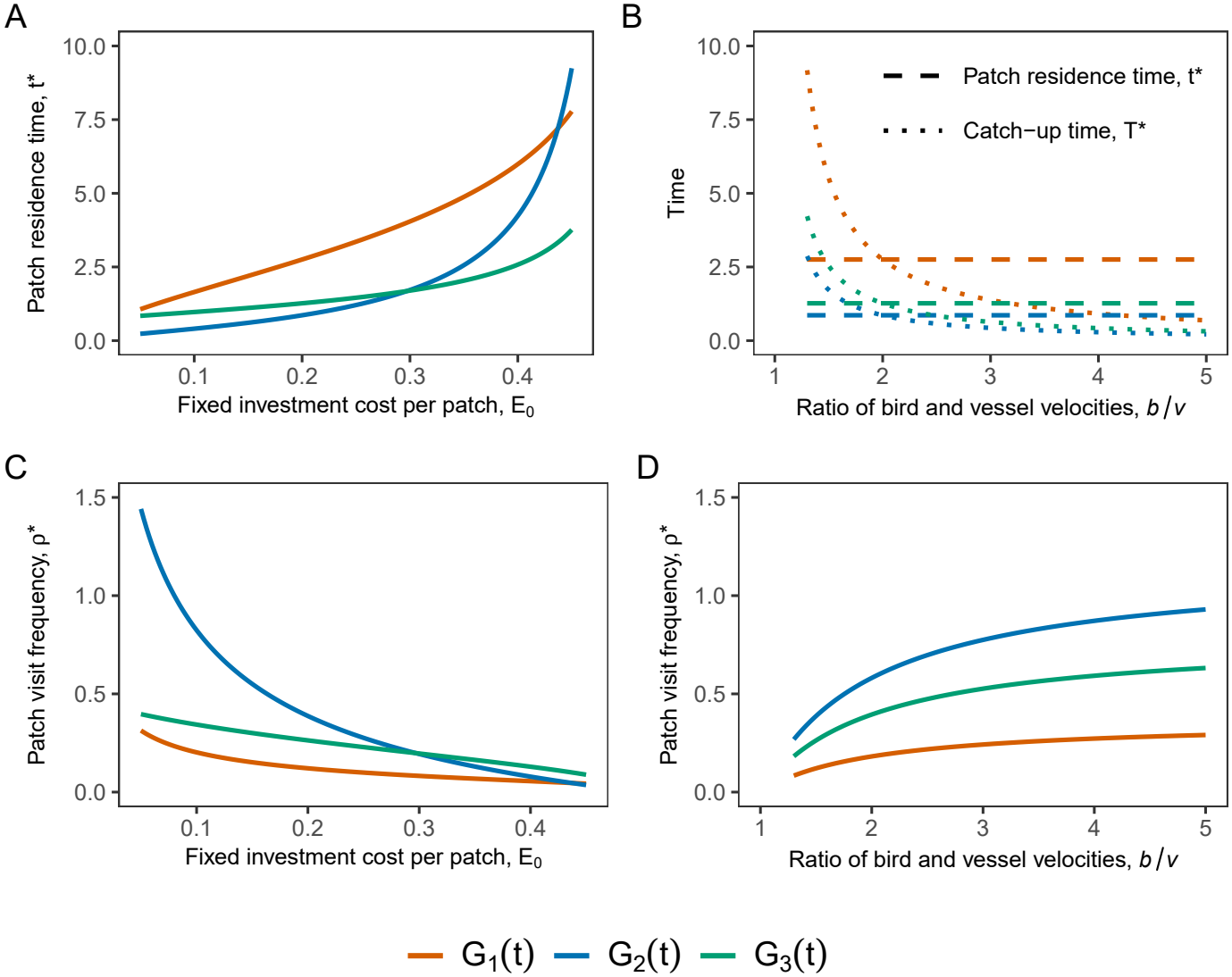
Predicting optimal residence times and patch visit frequencies. (A) Optimal patch residence times (*t*^*^) increase with increasing fixed investment costs (*E*_0_), as shown for three possible energy acquisition functions; in each case, *λ* = 0.5, *µ* = 0.5, *E*_*f*_ = 0.02. The same energy acquisition functions are used in the subsequent panels. (B) Optimal patch residence times *t*^*^ (dashed lines) are independent of bird velocity (*b*) and vessel velocity (*v*). Conversely, the corresponding catch-up times *T* ^*^ (dotted lines) decrease with increasing ratios of bird to vessel velocities (*E*_0_ = 0.2 in each case). (C) The frequency of visiting patches (*ρ*^*^, number of patches per unit time), decreases with increasing fixed investment costs (*b/v* = 1.5 in each case). This is equivalent to the frequency of approaching the vessel, and represents a potential proxy for bycatch risk. (D) Patch visit frequencies *ρ*^*^ increase with the ratio of bird velocity to vessel velocity (*E*_0_ = 0.2 in each case).

### 3.3 Energy gain and frequency of patch visits

Examination of Equation 12 indicates that the net rate of energy gain, *R*(*t*^*^), at optimal patch residence time, decreases with both the cost per unit time of catching up (*E*_*c*_) and foraging (*E*_*f*_ ), and increases with the ratio of bird velocity to vessel velocity (*b/v*), given that optimal residence time does not change with these parameters. The predicted relationships between optimal residence time, catch-up time and the bird and vessel velocities are shown in Figure 3B.

Further, by examination of Equation 13 in combination with the results above, we find that patch visit frequency (at optimal residence times) decreases with increasing fixed investment cost of foraging (Figure 3C), and increases with the bird’s velocity relative to the vessel (Figure 3D). This frequency is independent of the per-unit-time energetic costs of foraging and catching up (*E*_*f*_ and *E*_*c*_).

## 4 Discussion

Overall, we were able to adapt the Marginal Value Theorem to capture the dynamics created by foraging in the wake of moving agents, based on seabirds feeding behind fishing vessels. We find that the optimal time for a bird to leave a foraging patch occurs when the marginal net acquisition rate equals the average net acquisition rate across time in the patch. This finding differs from the original model as a consequence of the dependence of travel time on patch residence time.

As a result, the fixed investment costs of foraging in each patch and the shape of the energy acquisition function in the patch influence the optimal residence time. Specifically, we observe that residence time is longer when the fixed investment costs of foraging in each patch are higher. One example of a fixed investment cost for a seabird is the energy cost associated with taking off and landing in the patch. For seabirds that face particularly high costs associated with take-off and landing, such as large shear-soaring Procellariiformes, especially albatrosses, these costs can be very high, and strongly associated with overall foraging effort [Shaffer et al., 2001, Shaffer, 2011, Weimerskirch et al., 2000]. Consequently, all else being equal, we predict that these birds will have longer optimal residence times than birds with lower energy costs associated with take-off and landing. Further, if higher wind speeds reduce the energy cost of taking off from the water [Thorne et al., 2023], we predict that patch residence time should decrease with increasing wind speeds, as the fixed investment cost of foraging in each patch is reduced.

On the other hand, we find that the optimal patch residence time is independent of both the bird’s and vessel’s velocities, as well as the metabolic costs associated with foraging in the patch and catching up with the vessel. Hence, perhaps counter-intuitively, residence times should not vary with the velocity of the birds, which in the seabird-vessel system might depend on their flight speeds and/or the wind conditions, and should not depend on the velocity of the vessel, all else being equal. This relies on the assumption that the gross energy acquisition rate in the patch, and the fixed metabolic investment for foraging, do not depend on these parameters. However, if, for example, an increase in vessel velocity reduces food density and, consequently, reduces the rate of gross energy acquisition in the patch, this assumption would be violated. This could be tested in systems with variable vessel or bird velocities, for instance when seabird velocities are affected by changing wind conditions. Additionally, the effects of vessel velocity could be experimentally manipulated in artificial foraging-following systems, including the seabird-vessel system. Further, we found that the net rate of energy gain increases with the ratio of bird velocity to vessel velocity and decreases with higher metabolic rates. Under the predicted relationships, these variables would therefore impact the profitability of a foraging-following strategy, and hence may influence the likelihood of this foraging mode being observed across different systems.

Our model assumes a deterministic scenario, in which a bird can begin foraging once it catches up with the vessel, suggesting a near-constant supply of foraging patches. This is likely to be more applicable in certain foraging scenarios than others: for instance, behind industrial trawl vessels that continuously discharge whole fish and offal. However, the model may not fully capture scenarios where vessels provide food intermittently (e.g., when discards are batched to reduce bycatch risk [Kuepfer et al., 2022]) or in a less accessible manner (e.g., baited hooks behind longline vessels, especially with bycatch mitigation measures in place [Jiménez et al., 2020]). Finally, even if the specific assumptions of the model capture certain seabird-vessel interactions very well, we might expect that seabirds are not well adapted to efficiently forage behind vessels but instead to the very different dynamics of “natural” foraging scenarios. Therefore, the interplay of evolution and learning in honing seabird foraging behaviours may be crucial in determining how well seabirds are optimised to forage efficiently in this artificial system. Nonetheless, the seabird-vessel system lends itself well to the application of this model owing to the simple and predictable nature of vessel movement and resource availability. Empirically testing these predictions would require combining high-resolution tracking of individual birds with measurements of environmental conditions, particularly wind speed, and information on vessel activity and resource availability.

Better understanding of seabird foraging around vessels could, in turn, help inform conservation measures. Currently, the drivers of bycatch risk are poorly understood because vessel-based observers generally count birds without tracking individuals, and hence repeated interactions of individual seabirds with fishing vessels are difficult to study [Kuepfer et al., 2022,Jiménez et al., 2012]. Here, we model patch residence time and derive the frequency of approaching the vessel to exploit new patches, providing a potential measure of exposure to fishing operations and, consequently, a potential indicator of relative bycatch risk. We find this frequency decreases with the vessel’s velocity and with the fixed investment costs of foraging, and increases with the bird’s velocity. Equally, optimal residence times could be easily converted to examine the predicted proportion of time on the water or the average distance from vessel. These are further possible proxies for bycatch risk. If certain vessel operations or environmental conditions predict higher risk, these could be promising avenues for improving bycatch mitigation in the future.

Beyond seabird–vessel interactions, our findings may be applicable to a broader range of systems in which animals exploit foraging opportunities generated by the movements or activities of other organisms. Examples include birds following large mammals to feed on disturbed insects or other exposed resources, birds foraging behind agricultural machinery, and marine predators exploiting prey disturbed by moving vessels or other animals. In these systems, the forager benefits from resources made accessible by another agent, but must balance exploiting the current opportunity against maintaining proximity to the agent to access subsequent opportunities. Our model provides a framework for understanding this trade-off, in which the costs of reaching future resources are dependent on the time spent exploiting current ones. This represents a departure from classical patch-foraging models, where travel costs are generally treated as fixed and independent of patch residence time. More broadly, the framework could be extended to consider different relationships between the movement of the resource-generating agent and the availability of food, including scenarios where resource production is intermittent, resource availability depends on agent velocity, or multiple foragers compete to exploit the same opportunities. By identifying how resource acquisition, fixed investment costs, and the movement of the resource-generating agent jointly influence optimal patch residence time, our model provides a starting point for investigating foraging decisions in a wider range of dynamic environments.

## Acknowledgments

We thank Louise Maurice, Oliver Padget and Paulo Catry for assistance in the original black-browed albatross data gathering and analysis that inspired attention to this problem. Additionally, we thank Tiago Monteiro for feedback on an early version of the manuscript.

## Author Contributions

J.M.: Conceptualisation, Methodology, Formal Analysis, Investigation, Writing - original draft, Writing - review and editing, Visualisation; J.R.: Conceptualisation, Methodology, Formal Analysis, Investigation, Writing - review and editing, Visualisation; C.P.: Conceptualisation, Methodology, Formal Analysis, Investigation, Writing - review and editing; P.J.L.: Conceptualisation, Writing - review and editing; J.W.: Conceptualisation, Writing - review and editing; K.S-D.: Writing - review and editing; A.K.: Conceptualisation, Methodology, Writing - review and editing, Supervision; T.G.: Writing - review and editing, Supervision.

## Declaration of the use of generative AI

During the preparation of this manuscript, the authors used AI tools to assist with editing and improving the clarity and presentation of the text. All content was reviewed and edited by the authors, who take full responsibility for the contents of the manuscript.

